# Characterization of Rare Germline Variants in Brazilian Cancer Cohorts Using Current Artificial Intelligence Analysis Tools

**DOI:** 10.64898/2026.12.11.773425

**Authors:** Gabrielle Germek Coelho Santos, Daniel Henrique Ferreira Gomes, Julio Cesar da Silva Filho, Beatriz Stransky, Jorge Estefano Santana de Souza

## Abstract

Genetic variant analysis and pathogenicity prediction are fundamental to precision medicine and oncology, guiding cancer diagnosis and treatment strategies. However, established databases and prediction tools often lack representative data from underrepresented populations, such as the Brazilian population, which can lead to imprecise variant interpretation and false clinical evidence. Therefore, the aim of this study was to develop a methodology for identifying and characterizing germline variants in Brazilian cancer cohorts using machine learning algorithms implemented by DTreePred. As a result, eight novel pathogenic germline variants were identified, and four variants from reference literature were reclassified. These findings relied primarily on the performance of DTreePred, whose functional results contrast with those of other algorithms, combined with the use of complementary in silico pathogenicity prediction tools. Integrating these approaches provided broader informational coverage, highlighting the identified variants as potential candidates for clinical actionability. Overall, this study contributes to bridging gaps in Brazilian genomic representation and advances medical genetics in the country, although further investigations are required for full functional validation.

## INTRODUCTION

Single-nucleotide variations (SNVs) are alterations in the DNA that form the basis of human genetic diversity and are fundamental for the maintenance of life from the perspective of evolutionary biology [2]. Thus, different phenotypes are generated, which can contribute to adaptive advantages and, therefore, be preserved in the population, or influence the development of diseases [3]. Genetic research aimed at mapping genomic variants associated with phenotypes is well established thanks to the advance of the next-generation sequencing (NGS) technologies, which mostly relies on studies that compare family genomes, case-control cohorts, or the investigation of variants in population biobanks [4].

In precision medicine, greater diversity in a population’s genetic baseline presents more challenging biomedical implications, as exemplified by the Brazilian population. Shaped by its unique history, Brazil’s population predominantly comprises individuals of Amerindian, African, and European ancestry; it is widely considered one of the most admixed in the world, forming a complex mosaic of multiethnic haplotypes [5, 6]. In this scenario, genetic heterogeneity directly influences clinical variability. Evidence suggests that disease manifestations, even within the same clinical condition, differ significantly across individuals and regions due to the interplay of population-specific variants and localized founder effects [7]. Consequently, standard biomedical interventions often lack universal efficacy, emphasizing that genomic diversity must be integrated into risk stratification and clinical management [8].

Accurate classification and interpretation of variants are vital in genetic analysis. Currently, a wide range of computational tools is available, utilizing distinct methodologies to process various input data types. Nevertheless, the selection criteria for these predictive tools require careful consideration. Relying on tools that share similar methodological foundations can introduce systemic bias into clinical interpretation, potentially generating false-positive findings [9]. Furthermore, caution must be exercised to avoid tools prone to type 2 circularity errors [10]. Integrating predictive tools grounded in complementary approaches, such as evolutionary conservation, structural protein analysis and machine learning, can provide a more robust evaluation of pathogenicity and enhance predictive accuracy.

Despite representing a canonical model for population genetics due to its high degree of admixture, the Brazilian population remains severely underrepresented in global genomic repositories [11], which are still predominantly Eurocentric [12]. This persistent bias compromises the clinical utility of precision medicine, as current genomic tools and reference panels lack the resolution required to accurately analyze and interpret data from individuals with highly heterogeneous backgrounds [13]. The underrepresentation is especially critical in the field of oncology, where key clinical decisions are guided by the overall disease landscape of each patient. Accurate predictions of both known and novel mutations driving tumorigenesis and prognosis are therefore essential to optimize therapeutic strategies [14]. To mitigate this disparity, it is imperative to implement novel genomic approaches dedicated to elucidating the Brazilian mutational landscape and its respective medical repercussions. Here, we establish a methodological framework for characterizing rare germline variants in the Brazilian population through the re-analysis of high-grade serous ovarian cancer (HGSOC) cohort data [15]. DTreePred is a web-based application developed by our group to assess the pathogenicity of single-nucleotide variants (SNVs) [16]. It integrates a decision tree algorithm previously developed by our team [17], 15 machine learning algorithms, and classic pathogenicity predictors to classify missense variants, thereby reducing conflicting classifications across databases and increasing the reliability of the final output.

## MATERIALS AND METHODS

### Data Selection

The reference studies were selected from the National Center for Biotechnology Information (NCBI) PubMed public database (https://pubmed.ncbi.nlm.nih.gov/), from February to April 2025, to obtain the sequencing data using the following search terms: (Cancer OR Tumor [All Fields]) AND (Brazil* [All Fields]) AND (“Homo sapiens”[orgn]). Next, candidate studies were further selected based on the following inclusion criteria: studies published between 2020 and 2025; cancer-related studies; Next-Generation Sequencing (NGS) performed using the Illumina platform; studies focused on *Homo sapiens*; and investigations including Brazilian patients. Additionally, three algorithms were developed to optimize the search and screening of the articles. The raw sequencing data from the chosen study were obtained from the Sequence Read Archive (SRA, https://www.ncbi.nlm.nih.gov/sra).

### Alignment and variant calling

Alignment was performed using the BWA-MEM algorithm from the Burrows-Wheeler Aligner package (v0.7.12-r1039) against the GRCh38/hg38 reference genome. Samtools (v1.10, using htslib 1.10) was used to convert the aligned files from Sequence Alignment Map (SAM) to Binary SAM (BAM) format. Sequence organization and sorting were executed using the Picard toolkit (v2.20.3-SNAPSHOT), specifically the SortSam, ReorderSam, and MarkDuplicates tools. The initial step of Base Quality Score Recalibration (BQSR) was applied using the GATK BaseRecalibrator (v4.1.9.0). To distinguish sequencing artifacts from true biological variants, databases of known polymorphic sites, such as dbSNP and the 1000 Genomes Project, were utilized. Subsequently, a second recalibration step was performed using the GATK ApplyBQSR tool (v4.1.9.0).

Variant calling was executed with DeepVariant (v1.8.0.), associated with an orchestrator algorithm provided by DeepVariant, under the WES model. To evaluate the concordance between our data and the literature, samtools mpileup (v1.16.1) was utilized to screen our variant calls for any shared variants previously reported in the original study.

To evaluate whether patients sharing common variants exhibit any degree of relatedness, we used the IBSRelate tool, integrated into ANGSD software (v0.933), and KING (Kinship-based INference for GWAS; v2.3.2).

### Variant annotation and pathogenicity prediction

Variant functional annotation was carried out with snpEff/Snpsift toolkit (v5.1d). The following databases were consulted, according to their order of execution: ClinVar (June 11, 2023 release), COSMIC (v96). VCFTools (v0.1.13) was used to order the Variant Calling Format (VCF) file for dbNSFP (v4.4a) data integration. Next, other databases and functional impact predictors were consulted: BRCA1 [18], Alphamissense (v1), ExAC (v0.3.1) and ABraOM (SABE1171 dataset, May 17, 2021 release). The VCF file was submitted to a customized anonymization process, developed in Perl language, to remove pre-existent IDs prior to dbSNP (151 build, mapped with the genome reference GRCh38.p7) annotation. Variant pathogenicity prediction was executed with DTreePred [15].

To enhance the robustness of the analysis, the MutPred2, CADD, and EVE tools were accessed via the Ensembl Variant Effect Predictor online platform. In the cancer clinical context, CScape tool (v1.0.1) and the Cancer Genome Interpreter (CGI) platform (CGI Open version) were used to identify potential driver variants.

### Genomic mapping and functional pathway enrichment analysis

To characterize the genomic landscape of the identified variants, we mapped them onto canonical cancer gene sets, including oncogenes [19], tumor suppressor genes [20] and Cancer Hallmarks (manually curated list of 1,558 cancer hallmark genes assigned to 21 pathways and assembled by NanoString Technologies, Seattle, WA). Additionally, functional enrichment analysis was performed to identify the key biological pathways impacted by the mutational spectrum, using the R packages clusterProfiler (v4.18.4) and msigdbr (v26.1.0).

All scripts used for variant processing, functional annotation, and statistical analyses are accessible via GitHub (https://doi.org/10.5281/zenodo.20634569).

### Statistical analysis

As detailed in the preceding methodology, p-values were adjusted for multiple testing using the Benjamini-Hochberg false discovery rate (FDR) procedure within the clusterProfiler package. A threshold of p.adjust < 0.05 was considered statistically significant. All remaining genomic variant characterizations and predictor outputs were evaluated using descriptive statistics.

## RESULTS

### Article selection

Out of the 35 articles retrieved (Supplemental Table 1), the study by Amorim *et al*. [15] was selected for analysis, as it fully met all pre-established inclusion criteria. This study investigated the tumor-associated microenvironment (TME) immune profile and the mutational spectrum of homologous recombination repair pathway genes in 17 patients diagnosed with high-grade serous ovarian cancer (HGSOC), aiming to identify platinum resistance biomarkers. Raw sequencing data were retrieved from the NCBI BioProject database under accession number PRJNA1102648.

### Variant detection and filtration by DTreePred

17 samples were evaluated for variant detection, yielding a total of 2,012 variants (Fig 1A). Mapping variants against cancer-related gene sets revealed that 1,280 identified variants fell within the analyzed panels, with the highest concentration in Hallmark pathway genes (Fig 1B). Functional enrichment analysis of Hallmark pathways using the clusterProfiler and msigdbr R packages identified E2F targets as the genes most significantly affected (Figure 1C). These genes regulated by the E2F family of transcription factors are tightly related to cell proliferation, differentiation, apoptosis, DNA repair and cell cycle progression, and its dysregulation is well established across various malignancies, including ovarian, breast, prostate, and colorectal cancers [21, 22]. Next, the G2/M checkpoint pathway was identified, which ensures that DNA replication has occurred accurately and allows for the repair of replication errors. Dysregulation of this pathway is associated with breast cancer, melanoma, and hepatocellular carcinoma [23]. The third significantly enriched pathway was apoptosis. The dysregulation of anti-apoptotic proteins is implicated, for example, in prostate cancer progression [24]. Next, the UV response pathway was enriched, which affects several molecular mechanisms and can lead to the development of various skin cancers. Acute exposure alters gene expression, causing both the upregulation and downregulation of mRNAs and microRNAs [25]. The next enriched pathway was PI3K/AKT/mTOR signaling, which plays a key role in regulating cell growth, proliferation, and survival [26]. Alterations in the expression of these proteins contribute to the oncogenic activation of this signaling cascade in various cancer types, such as ovarian, bladder, and breast cancers [27]. Finally, the TGF-β signaling pathway was enriched, a family highly conserved across species. It mediates diverse biological processes, including cell growth and differentiation from embryonic to adult stages [28]. In an oncogenic context, the TGF-β pathway exhibits a dual role depending on disease stage and progression, acting as a tumor suppressor in early stages and as a promoter of oncogenesis in advanced stages. This pathway is linked to the progression of lung, breast, and colorectal cancers [29].

**Fig 1.**
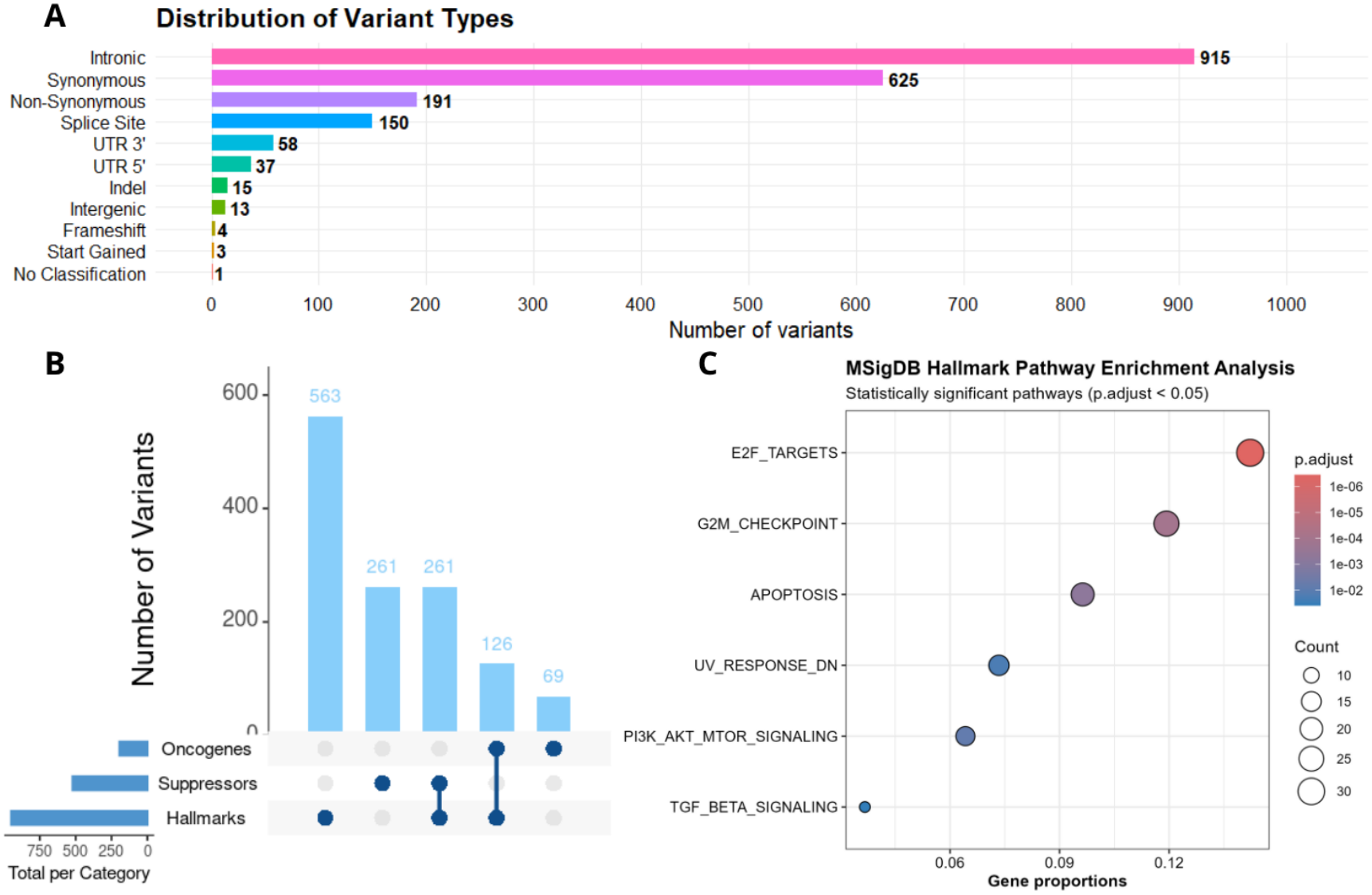
Mutational profile, gene categorization, and functional pathway enrichment analysis of the identified variants. (A) Distribution of detected variant types. (B) Distribution of variants located within canonical cancer gene sets (oncogenes, tumor suppressor genes, and Cancer Hallmarks). (C) MSigDB hallmark pathway enrichment analysis for statistically significant pathways (p.adjust < 0.05$). UTR: Untranslated Region; Indel: Insertion/Deletion; p.adjust: adjusted p-value (Benjamini-Hochberg correction).

After pathogenicity prediction using DTreePred, the number of candidates was drastically reduced to eight final missense pathogenic variants (Table 1, Section A). Because DTreePred specifically assesses the pathogenicity of non-synonymous variants within coding regions, the initial input set was constrained. Functional annotation results showed absence of clinical interpretations from ClinVar for almost all variants, with the exception of c.1753C>A variant, which was classified as of uncertain significance (VUS), and functional predictions by SIFT (Table S2, Section A), with the exception of the c.1357T>G variant, which was classified as deleterious (D). In contrast, DTreePred classified all variants as Pathogenic (P). Regarding allele frequency, it was also absent across most databases—both international, such as 1000 Genomes and gnomAD, and national, such as ABraOM, except for the c.1753C>A variant, which exhibited an allele frequency of 0.0016% in gnomAD. Regarding pathogenicity scores evaluated by CADD, MutPred2, and EVE, overall consensus on pathogenicity was observed, except for specific scores indicating potential benignity (0.16 for the c.817A>C variant in MutPred2 and 0.47 for the c.753C>G variant in EVE) and the absence of scores for the c.817A>C and c.1357T>G variants in EVE (Table S2, Section A). Driver variant assessment by CScape yielded high scores for nearly all variants, except for c.753C>G, which received no score. Finally, the Cancer Genome Interpreter classified the c.1753C>A variant as ‘Passenger’ and returned no classification for the remaining variants (Table S2, Section A). We identified four frameshift variants with high pathogenic potential, none of which were observed in the gnomAD, 1000 Genomes, or ABraOM databases. Notably, two variants showed elevated CADD scores (35 and 33), further supporting their deleterious potential.

**Table 1.** Functional annotation and ACMG classification of identified and reclassified variants.

| **Section A: Variants identified in this study** |  |  |  |  |  |  |
| **Variant (hg38)** | **Gene** | **Patient ID** | **ClinVar** | **DTreePred** | **CADD** | **1000G** |
|---|---|---|---|---|---|---|
| chr1:158669488 (c.1753C>A) | *SPTA1* | SRR28749984; SRR28749986 | VUS | P | 23.8 | - |
| chr1:204544679 (c.817A>C) | *MDM4* | SRR28749977; SRR28749988; SRR28749990 | - | P | 21.5 | - |
| chr21:38383507 (c.1357T>G) | *ERG* | SRR28749976; SRR28749983; SRR28749988 | - | P | 25.9 | - |
| chr6:161785890 (c.753C>G) | *PRKN* | SRR28749987; SRR28749988 | - | P | 25.1 | - |
| chr10:11059827 (c.2249delA) | SMC3 | SRR28749992; SRR28749983; SRR28749981; SRR28749980; SRR28749977; SRR28749989 | - | P | - | - |
| chr15:92997085 (c.3734delA) | CHD2 | SRR28749982; SRR28749981; SRR28749980; SRR28749978; SRR28749989; SRR28749988 | - | P | 35 | - |
| chr3:30650379 (c.458delA) | TGFBR2 | SRR28749992; SRR28749991; SRR28749983; SRR28749979; SRR28749978; SRR28749977; SRR28749990; SRR28749989; SRR28749984 | - | P | 33 | - |
| chrX:124047497 (c.812_813delGG) | STAG2 | SRR28749983; SRR28749982; SRR28749981; SRR28749988 | - | P | - | - |
| **Section B: Reclassified variants from the literature** |  |  |  |  |  |  |
| chr11:108247111 (c.1049C>T) | *ATM* | SRR28749989 | VUS | P | 25.8 | - |
| chr17:61808498 (c.887A>G) | *BRIP1* | SRR28749978 | VUS | P | - | - |
| chr17:61743034 (c.2358T>G) | *BRIP1* | SRR28749987 | New | P | - | - |
| chr14:68468236 (c.1022G>C) | *RAD51B* | SRR28749983 | New | P | 28.0 | - |

In silico functional prediction is summarized. Full predictor scores (including individual EVE and MutPred2 metrics), complete allele frequency spectrums (e.g., gnomAD, ABRAOM), and detailed driver gene annotations (CScape and Cancer Genome Interpreter) are available in Supplemental Table 2.
VUS, variant of uncertain significance; P, pathogenic.

As to the variants identified in the initial workflow, the DTreePred algorithm was applied to evaluate their functional impact. Only non-synonymous variants predicted as pathogenic were selected for downstream comparative analysis, yielding a final set of four variants (Table 1, Section B). Notably, DTreePred provided greater diagnostic resolution than ClinVar by predicting all four variants as pathogenic, in contrast to the uncertain or incomplete clinical assertions retrieved from the ClinVar database. In silico predictive analyses from the additional tools yielded results consistent with the variants identified in the current study, characterized by an absence of allele frequency records in the 1000 Genomes database, a broad consensus regarding variant pathogenicity, and a lack of documented classification in the Cancer Genome Interpreter (Table S2, Section B).

### Reported Genes

Regarding biological functions, the genes carrying the identified variants display diverse cellular roles (Table 1, Section A). *SPTA1* encodes α-spectrin, a structural component of the erythrocyte cytoskeleton [30, 31]. *MDM4* regulates p53 levels alongside *MDM2* to maintain cellular homeostasis [32], while *ERG* is involved in angiogenesis, cell proliferation, and differentiation [33]. *PRKN* functions in mitophagy to preserve mitochondrial homeostasis and is a known tumor suppressor in ovarian cell lines, where its downregulation promotes tumor progression [34]. *SMC3* encodes a cohesin complex subunit essential for sister chromatid cohesion and genomic stability, with variants strongly associated with Cornelia de Lange syndrome [35]. *CHD2* encodes a chromatin-remodeling protein that regulates gene expression, where heterozygous variants are linked to neurological disorders such as epilepsy and autism spectrum disorder [36]. *TGFBR2* encodes a transmembrane serine/threonine kinase receptor in the TGF-β signaling pathway that regulates cell differentiation and tumorigenesis, and is associated with hereditary syndromes (Loeys-Dietz and Ehlers-Danlos) as well as cervical, lung, and colorectal cancers [37, 38]. Finally, *STAG2* also functions as a cohesin complex component involved in DNA repair and genomic stability [39].

### Sample relatedness and kinship analysis

Kinship analysis performed with IBSrelate revealed six sample pairs with kinship coefficients ranging from 0.05 to 0.08, a range consistent with third-degree relatedness according to established thresholds [40]. Notably, the relationship between samples SRR28749984 and SRR28749986 yielded a kinship coefficient of approximately 0.37, falling within the expected threshold for monozygotic twins or duplicate samples (ϕ > 0. 354) [40]. Concordantly, KING analysis demonstrated a consistent pattern, where the same sample pair displayed a kinship coefficient of 0.4269. Furthermore, the SRR28749980–SRR28749991 pair reached a kinship coefficient of approximately 0.07 in both IBSrelate and KING analyses, further confirming third-degree relatedness for this pair.

## DISCUSSION

The aim of this study was to develop a methodology for detecting novel germline pathogenic variants in populations underrepresented in international databases, such as the Brazilian population, through the application of the DTreePred tool. Using this methodology, we identified additional variants in the reference study HGSOC cohort, with potential clinical implications beyond the findings of the reference study, and revealing a more comprehensive mutational landscape. Analyzing the functional profile of the genes associated with the identified variants reveals that most exhibit no direct link to ovarian cancer. This scenario raises an important clinical caveat: although the presence of a single isolated variant may not be sufficient to trigger a pathological phenotype, such discoveries may represent clinically relevant incidental findings, suggesting latent predispositions or cumulative risks for other clinical conditions beyond what was anticipated in the reference study.

In light of these findings, it is essential to acknowledge that the identification of pathogenic variants in this study, as well as all assessments regarding their functional impacts and clinical relevance—was primarily made possible by the performance of DTreePred, which efficiently and accurately distinguished variants candidates for further investigations. Without its application, correctly describing them would have been significantly more challenging, as most lack records in established repositories, and when available, the information is often conflicting and fails to reach a consensus. This limitation represents the most critical issue within the scope of precision medicine, given that determining the functional profile of a variant is one of the main pillars, if not the cornerstone, for conducting clinical analyses aimed at diagnosis and treatment. Lacking certainty regarding whether a variant plays a deleterious role in a patient’s biological system can compromise clinical evaluation and adversely affect future therapeutic decision-making.

Notably, in both the present study and the reference study, only two variants from each set possess dbSNP (Database of Single Nucleotide Polymorphisms) identification records. Upon investigating the records of these four variants, we observed that two of them (rs368469337 from our study and rs375049090 from the reference study) were concurrently submitted in 2013 by the same primary project, the NHLBI Exome Sequencing Project. Although this observation does not constitute a final proof, it supports the concept that oncogenesis and the clinical expression of cancer arise from an interactive interplay between inherited germline variants and acquired somatic mutations.

Kinship analysis of the sample pair SRR28749984–SRR28749986 revealed a few isolated point differences. However, these are insufficient to either confirm the hypothesis of biological replicates or exclude a twin relationship. Furthermore, the c.1753C>A variant was observed in both samples and, given its presence in cohorts beyond the one studied here, provides further reason not to rule out a possible familial connection. Importantly, the reference article for this cohort does not report any degree of kinship among the patients.

This study has several limitations that should be acknowledged. First, because the raw sequencing data from the reference cohort originated from a targeted gene panel with a limited sample size (*n* = 17), the analytical scope and resolution of the proposed methodology were more constrained than would be achieved with a larger cohort derived from whole-genome sequencing (WGS). Second, selecting an appropriate reference cohort presented substantial challenges due to a lack of essential metadata and raw data availability in public repositories, which limited dataset re-analysis and restricted our final selection choices.

## CONCLUSION

In summary, we established a reproducible analytical pipeline incorporating DTreePred for the pathogenicity prediction and reclassification of rare germline variants derived from public sequencing repositories. The application of this workflow to a Brazilian ovarian cancer panel cohort identified actionable variant candidates and underscored the importance of population-specific genomic curation.

Given the historical underrepresentation of Latin American populations in global genomic databases, this methodology provides a structured approach for refining variant interpretation in regional cohorts. Future studies leveraging larger sample sizes and whole-genome sequencing (WGS) will be crucial to fully validate these findings and expand the catalog of pathogenic germline variants in the Brazilian population.

## ASSOCIATED DATA

All algorithms, custom scripts, and gene lists used in this study are publicly available on GitHub at: [https://doi.org/10.5281/zenodo.20634569].

